# Influenza virus alters the functional activity of exosomes secreted by FLEH cells

**DOI:** 10.64898/2026.12.10.772954

**Authors:** N.V. Gavrilova, V.V. Kirenskaya, A.S. Klochev, O.V Dovbysh, N.A. Verlov, V.S Burdakov, A.V. Sokolov, E.I. Sakhenberg, A.V. Vasin, Ya.A. Zabrodskaya

## Abstract

**Introduction:** Exosomes are small (30–150 nm) membrane-bound vesicles secreted by all cell types and involved in intercellular signaling. Their role in the pathogenesis of influenza A virus (IAV) infection remains incompletely understood: they may promote viral spread and immune evasion or serve as a platform for initiating antiviral responses. In our previous study using an A549 cell model, we demonstrated that exosomes isolated from infected cells can downregulate several immune response-related genes and enhance influenza virus replication.

**The aim** of this study was to assess changes in the protein profile of A549 cells induced by exosomes secreted by infected cells and to determine whether the previously observed effect also applies to exosomes derived from normal cells, using human embryonic lung fibroblasts (FLEH) as a model.

**Materials and methods:** Exosomes secreted by infected (EV) and uninfected (E) A549 and FLEH cells were isolated by sequential ultracentrifugation and sucrose density gradient separation; fractions positive for HLA-I or CD63 and negative for NP were pooled. The protein composition of A549 cells following stimulation with E_A549_ and EV_A549_ was assessed by polyacrylamide gel electrophoresis (PAGE), densitometry, and mass spectrometric identification. The effects of E_FLEH_ and EV_FLEH_ on IAV replication in MDCK cells were assessed by in-cell ELISA, while changes in the expression of *AnxA1, COX2, NF-κB, MxA*, and *TGFBR1* were evaluated by quantitative real-time PCR. Exosomal microRNA targets were analyzed using TargetScanHuman 8.0, miRDB 6.0, and miRWalk 3.0, followed by KEGG pathway enrichment analysis.

**Results:** EV_A549_ reduced the levels of TGFBR1, HSP90, actin, α-enolase, and pyruvate kinase in naïve A549 cells without affecting GAPDH, annexin A2, aldose reductase, or triosephosphate isomerase. In-cell ELISA showed that both E_FLEH_ and EV_FLEH_ reduced IAV replication in MDCK cells in a dose-dependent manner. EV_FLEH_ increased *AnxA1* and *NF-κB* expression and decreased *TGFBR1* expression; *COX2* and *MxA* expression did not change significantly, indicating the absence of virus in the samples. MicroRNA profiling implicated microRNAs with altered abundance in the regulation of MAPK and TGF-β signaling pathways, as well as cancer-related KEGG pathways. The differences in the effects of EV are likely attributable to differences in the composition of exosomes derived from tumor (A549) and normal (FLEH) cells.

**Conclusion:** Exosomes derived from infected A549 cells alter the protein profile of naïve cells, reducing TGFBR1 levels; suppression of *TGFBR1* expression was demonstrated in the FLEH model. The direction of exosomal effects depends on the producer cell type, and the TGF-β receptor may represent a potential target of exosome-mediated modulation in influenza pathogenesis.

## 1. INTRODUCTION

Exosomes are the subject of active research in the fields of molecular and cellular biology and virology. Exosomes are small (30–150 nm) membrane-bound vesicles that form within cells inside multivesicular bodies and are subsequently released into the extracellular environment via exocytosis. Exosomes are secreted by virtually all cell types; consequently, their composition can reflect the functional state of a cell, both under normal conditions and in various pathological states [1].

Exosomes play a key role in intercellular signaling: they transport a wide range of molecules, including proteins, lipids, carbohydrates, and nucleic acids (DNA, mRNA, microRNA, etc.). The composition of exosomes can vary depending on the cell type, its physiological state, and external influences. Given these characteristics, exosomes are considered potential biomarkers and therapeutic agents for various diseases, including cancer, neurodegenerative, autoimmune, and infectious conditions [2]. Attention has been paid to the role of exosomes in the pathogenesis of viral infections. Exosomes can either enhance the body’s antiviral defenses or, conversely, facilitate the spread of a virus and help it evade the immune response. It has been shown that some viruses can utilize exosomal pathways to exit cells and transfer genetic material to other cells [3]. This hypothesis is being most actively investigated using models of human immunodeficiency virus, Epstein-Barr virus, and hepatitis C virus. However, in the case of influenza A virus (IAV), the role of exosomes has not yet been definitively established.

In recent years, evidence has emerged that cells infected with the influenza virus release exosomes with a composition that differs from that of exosomes secreted by uninfected cells [4]; furthermore, these exosomes can modulate viral infection in vitro. However, the molecular mechanism by which exosomes influence the infection of intact cells remains unclear. Potential approaches for assessing the contribution of exosomes to the development of influenza infection include analyzing the

## 2. MATERIALS AND METHODS

### 2.1 Cells and influenza virus

The study utilized FLEH cells (human fetal lung fibroblasts; Biolot, Russia), A549 cells (human lung carcinoma; ATCC CCL-185), and MDCK cells (Madin-Darby canine kidney cells; IRR FR-58). The FLEH and A549 cell lines were cultured in growth medium (DMEM; composition of exosomes secreted by infected versus uninfected cells, as well as examining changes in gene expression and the protein profile of intact cells exposed to these exosomes.

Following influenza virus infection, cells begin to actively secrete exosomes with an altered molecular composition. It has been shown that exosomes derived from respiratory epithelium infected with the influenza A virus contain viral RNA and proteins, including fragments of hemagglutinin and nucleoprotein (NP). They may also carry microRNAs that regulate the expression of genes involved in the immune response, as well as components capable of activating Toll-like receptors in neighboring cells [5].

Exosomes play an ambivalent role in influenza: on the one hand, they facilitate the spread of the viral infection and help the virus evade the immune system, while on the other, they can serve as a platform for initiating an antiviral response [3,6]. For instance, they can enhance the production of type I interferons, activating NK cells, and modulating the function of dendritic cells. Some studies suggest that exosomes containing viral RNA can act as natural adjuvants, boosting the immune response during vaccination. Exosomes may also contribute to the development of chronic inflammation, the exacerbation of an infection, and the onset of complications, including autoimmune conditions. It has been shown, for example, that exosomes can carry pro-inflammatory molecules that trigger neutrophil infiltration and cause tissue damage in the respiratory tract.

In our previous study using an A549 cell model, we showed that exosomes isolated from infected cells can suppress several genes associated with the immune response, thereby enhancing influenza virus replication [4]. The aim of this study was, first, to evaluate changes in the protein profile of A549 cells induced by exosomes secreted by infected cells, and, second, to compare the effects of exosomes secreted by tumor (A549) cells versus normal (FLEH) cells on influenza virus replication.

BioinnLabs, Russia) supplemented with 10% fetal bovine serum (FBS; Gibco, USA) at 37 °C in an atmosphere containing 5% CO2. The MDCK cell line was cultured in growth medium (Alpha-MEM; Biolot, Russia) supplemented with 5% fetal bovine serum (Biolot, Russia) under the same conditions.

The study employed the influenza virus A/Guangdong-Maonan/SWL/1536/2019 (H1N1)pdm09, which had an infectious titer of 3.2 × 10^8^ TCID50/mL in MDCK cell culture (measured after 24 hours). The virus was obtained from the collection of the Smorodintsev Research Institute of Influenza (Ministry of Health of the Russian Federation).

### 2.2 Cell culture and infection for exosome production

A 90% confluent monolayer of FLEH and A549 cells was infected with the influenza A/Guangdong-Maonan/SWL/1536/2019 (H1N1)pdm09 virus at a dose of 3.2 × 10^6^ TCID_50_/mL (as determined in permissive MDCK cells). The infection was carried out in serum-free maintenance medium (DMEM) supplemented with 100X Penicillin-Streptomycin (Biolot, Russia) and 1 µg/mL TPCK-treated trypsin (Thermo Fisher, USA). After one hour, the inoculum was aspirated, and the cells were washed twice with DPBS (Biolot, Russia). Subsequently, maintenance medium (lacking TPCK-treated trypsin) was added to the infected cells, which were then incubated at 37 °C in a 5% CO_2_ atmosphere for 36 hours (for FLEH cells) or 24 hours (for A549 cells). Following this incubation period, the culture medium was collected for the isolation of extracellular vesicles (EVs). To obtain EVs from intact (uninfected) cells, the same procedure was performed, but without the addition of the influenza virus.

### 2.3 Exosome isolation

Exosomes were isolated using sequential ultracentrifugation and sucrose gradient separation, following the method described in [4]. Briefly, cell culture supernatants collected from three T225 flasks (TPP Techno Plastic Products AG, Switzerland) were subjected to sequential centrifugation at 3,000 × g and 10,000 × g for 30 minutes at 4 °C. Subsequently, the exosomes were pelleted by centrifugation at 110,000 × g for 2 hours at 4 °C. The resulting pellet was resuspended in 300 µL of PBS (Sigma-Aldrich, USA), loaded onto a sucrose step gradient (15%, 25%, 35%, 45%, and 55% w/v) prepared in PBS, and centrifuged at 210,000 × g for 19 hours at 4 °C. The fractions obtained from the gradient were analyzed for the presence of exosomal marker proteins and influenza virus structural proteins using dot blotting. Fractions containing exosomes were pooled, diluted with PBS, and pelleted again by centrifugation at 110,000 × g for 2 hours at 4 °C. The morphological characteristics of the samples were examined using transmission electron microscopy (TEM).

### 2.4 Dot blotting

The characterization of exosomes and the identification of target exosomal and viral fractions via dot blotting were performed according to the protocol described in [4].

For this purpose, 1 µL of each fraction or exosome sample was applied to a prepared nitrocellulose membrane (Bio-Rad, USA). Once completely dry, the membrane was incubated for 1 hour in a blocking solution consisting of 5% non-fat dry milk (Blotting Grade Blocker Non-Fat Dry Milk, Bio-Rad, USA) in PBST (PBS supplemented with 0.1% Tween-20; Bio-Rad, USA). Following this, the membrane was washed once with PBST for 5 minutes. It was then incubated for 1 hour in a solution of primary antibodies (diluted in the blocking solution to a concentration of 1 µg/mL). The primary antibodies used were mouse monoclonal antibodies against exosome marker proteins, specifically anti-HLA-I (ab70328, Abcam, UK) or anti-CD63 (ab8219, Abcam, UK), as well as an antibody against the nucleoprotein (NP) of influenza A virus (clone 6D11) [7]. The membrane was subsequently washed twice with PBST for 15 minutes and then incubated for 1 hour in a solution of secondary antibodies, also diluted in the blocking solution to a concentration of 1 µg/mL. The secondary antibodies used were goat anti-mouse IgG conjugated to horseradish peroxidase (Bio-Rad, USA). Finally, the membrane was washed twice with PBST for 10 minutes. The results were visualized using the Clarity Western ECL Substrate reagent kit (Bio-Rad, Hercules, CA, USA) and the ChemiDoc XRS+ imaging system (Bio-Rad, Hercules, CA, USA).

### 2.5 Transmission electron microscopy (TEM)

For the morphological characterization of exosomes by TEM, 10 µL of the sample was applied to 300-mesh copper grids (Electron Microscopy Sciences, USA) coated with collodion. Subsequently, the samples were stained using the negative staining technique [8]. Measurements were performed using a JEM 1100 electron microscope (JEOL, Japan) at an accelerating voltage of 80 kV.

### 2.6 Quantitative characterization of exosomes

The quantity of E and EV (exosomes and extracellular vesicles) obtained was determined based on the cholesterol concentration in the sample, following the approach described in [9]. To this end, a calibration curve was first constructed, correlating cholesterol concentration (µM) with the number of exosomes (particles/mL). Exosomes were isolated from the blood serum of five healthy volunteers, as well as from the supernatants of FLEH cells cultured for 36 hours in a serum-free medium. The cholesterol concentration in the exosomes was measured using a commercial Amplex Red Cholesterol Assay Kit (Thermo Scientific, USA), in accordance with [10]. The number of exosomes in each sample was determined via nanoparticle tracking analysis (NTA). Based on the data obtained, a plot of cholesterol concentration versus particle count was generated (Figure 1). Subsequently, a linear fit to the data was performed using the least-squares method (Y = 2.804 × 10^−12^X, R^2^ = 0.9591, where Y is the cholesterol concentration in µM, and X is the number of particles per mL).

**Figure 1.**
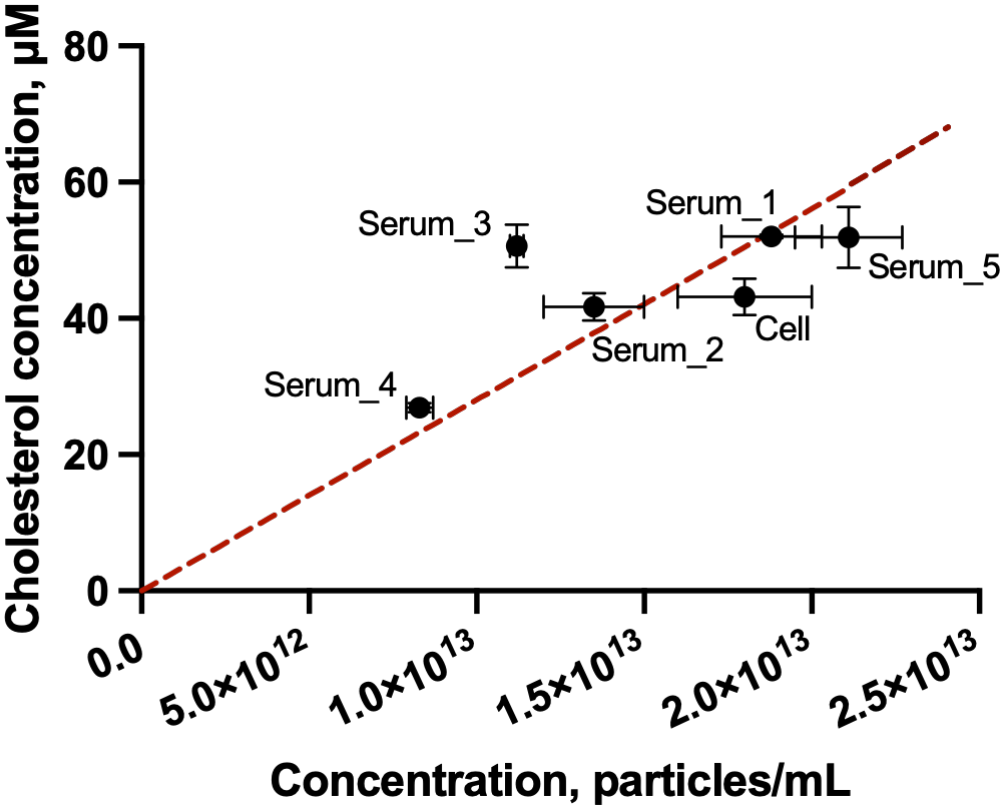
Dependence of cholesterol concentration on the number of exosomes. In the graph: Serum_1 – Serum_5 represent exosomes from blood serum, while “Cell” represents exosomes from the supernatants of FLEH cells.

For exosomes isolated from A549 and FLEH cells— both infected (EV) and uninfected (E) with the influenza virus—cholesterol concentrations were measured using the Amplex Red Cholesterol Assay Kit, after which the number of exosomes per mL of the test sample was calculated (Table 1).

**Table 1.** Concentration of exosomes isolated from samples of infected and uninfected cells.

| **Exosome type** | **Cell** | **Cholesterol concentration, µM** | **Concentration, particles/mL** |
|---|---|---|---|
| E<sub>FLEH</sub> | FLEH | 0.105 ± 0.009 | (0.376 ± 0.032) x 10<sup>11</sup> |
| E<sub>A549</sub> | A549 | 0.102 ± 0.007 | (0.362 ± 0.027) x 10<sup>11</sup> |
| EV<sub>FLEH</sub> | FLEH | 0.148 ± 0.009 | (0.528 ± 0.033) x 10<sup>11</sup> |
| EV<sub>A549</sub> | A549 | 0.104 ± 0.004 | (0.372 ± 0.014) x 10<sup>11</sup> |

### 2.7 Stimulation of A549 and FLEH cells with E and EV exosomes

Exosomes (E_A549_ or EV_A549_) were added to a 24-hour-old monolayer of A549 cells in T75 flasks (TPP Techno Plastic Products AG, Switzerland) at a ratio of 1000 exosomes per cell. Unstimulated A549 cells served as a control. Following a 24-hour incubation under standard conditions (37 °C, 5% CO2), the culture medium was removed, and the cells were washed twice with sterile DPBS. The cells were then detached from the flask surface using a trypsin-versene solution (Biolot, Russia). The resulting cell suspensions were transferred to clean centrifuge tubes and resuspended in 0.1 M bicarbonate buffer (pH 8.5) for subsequent analysis of the cellular protein profile (sections 2.8–2.10).

Exosomes (E_FLEH_ and EV_FLEH_) were added to A549 cells seeded in 24-well plates (TPP Techno Plastic Products AG, Switzerland) at a density of 80,000 cells per well. The exosomes were administered at concentrations of 30, 100, 300, and 1000 exosomes per cell in a culture medium (DMEM, BioinnLabs, Russia) supplemented with 100X penicillin-streptomycin (Biolot, Russia). The cells were then incubated for 24 hours at 37 °C in an atmosphere of 5% CO2. After this period, the culture medium was removed, and total RNA was isolated from the cells (section 2.11).

### 2.8 Electrophoretic separation of proteins

Proteins obtained from A549 cells – either following stimulation (E_A549_ or EV_A549_) or without stimulation – were labeled with two fluorescent dyes, Cy3 Mono NHS Ester and Cy5 Mono NHS Ester (GE Healthcare, UK), according to the manufacturer’s instructions. Following labeling, samples with different labels were mixed in pairs (1 µg of each), and the proteins were precipitated using 90% ice-cold acetone and incubated for 3 hours at −20 °C. Unlabeled proteins from cell lysates were precipitated in the same manner, using 10 µg of protein. The samples were then centrifuged at 13,500 × g for 15 minutes. The supernatant was removed, and the pellet was air-dried at room temperature until the acetone had completely evaporated. The pellet was resuspended in 20 µL of Laemmli buffer containing β-mercaptoethanol (62.5 mM Tris-HCl, pH 6.8; 350 mM β-mercaptoethanol; 2% SDS; 0.01% bromophenol blue; 11% glycerol). Subsequently, the proteins were separated by polyacrylamide gel electrophoresis (PAGE) according to the Laemmli method, using an 8–17% gradient gel.[11]

### 2.9 Densitometry and statistical analysis

Following electrophoresis in a polyacrylamide gel (PAGE), the dye-labeled proteins were imaged using a ChemiDoc MP gel documentation system (Bio-Rad, USA) by scanning in two separate channels (Cy3 and Cy5). The images were then analyzed with Image Lab software (Bio-Rad, USA). For each sample, protein bands were identified such that the number and electrophoretic mobility of the bands were consistent across all samples. The area under the peak for each band was determined and subsequently normalized to the total intensity of all bands in the corresponding lane. Differences between groups were evaluated using one-way analysis of variance (one-way ANOVA) in GraphPad Prism software. Differences were considered statistically significant at p < 0.05.

### 2.10 Mass spectrometric identification of proteins

Following SDS-PAGE, the gels containing unlabeled samples were stained with a colloidal Coomassie solution (10% (v/v) orthophosphoric acid, 10% (w/v) ammonium sulfate, 0.12% (w/v) Coomassie Blue G250, 20% (v/v) methanol), as described in [12].

All bands corresponding to those noted in section 2.10 were excised from the gel and prepared for protein identification via mass spectrometry. Each excised gel fragment was destained (washed twice with 100 µL of a solution containing 30 mM ammonium bicarbonate and 40% acetonitrile in water) and dehydrated using 100% acetonitrile; the acetonitrile was then removed, and the gel fragment was left to air-dry until the solvent had completely evaporated. Subsequently, 2 µL of a trypsin solution (20 µg/mL in 50 mM ammonium bicarbonate) was added to the gel fragment, and the sample was incubated overnight at 37 °C in a “Gnom” dry-block thermostat. The reaction was terminated by adding 3 µL of a solution containing 1% trifluoroacetic acid (TFA) and 10% acetonitrile in water.

To identify the proteins, the resulting mixture of tryptic peptides was applied to a steel target plate along with a DHB (2,5-dihydroxybenzoic acid; Bruker, Germany) matrix. The samples were then analyzed on an UltrafleXtreme MALDI-TOF/TOF mass spectrometer (Bruker, Germany) in reflectron mode, with detection of positive ions. For each spectrum, at least 5,000 laser pulses were accumulated. The spectra were calibrated using the flexAnalysis software based on an internal standard (trypsin autolysis peaks at m/z 842.51 and 2211.01). Protein identification was performed using MASCOT (http://www.matrixscience.com/) [13] by searching the SwissProt database (https://www.uniprot.org/), with the search restricted to human proteins. Methionine oxidation and deamidation were specified as variable modifications. The [14]mass tolerance was set to 50 ppm. One missed cleavage by trypsin was allowed. Identification results were considered reliable if the protein score exceeded the threshold value (p < 0.05).

### 2.11 Polymerase chain reaction

Total RNA was extracted from A549 cells, obtained as described in section 2.8 following stimulation with varying amounts of E_FLEH_ and EV_FLEH_, using the “Lira” reagent (Biolabmix, Russia). cDNA was synthesized via reverse transcription using the RNAscribe RT kit (Biolabmix, Russia), which includes a preliminary DNase treatment step. mRNA levels for the *NF-kB, AnxA1*, and *TGFBR1* genes were quantified by real-time PCR (RT-qPCR) using the BioMaster HS-qPCR (2×) kit (Biolabmix, Russia) on a CFX96 Touch thermal cycler (Bio-Rad, USA). Relative expression was calculated using the ΔΔCt method, with [15]*GAPDH* serving as a housekeeping gene. The primer and oligonucleotide probe sequences for the *GAPDH, AnxA1*, and *NF-kB* genes are consistent with those previously published in [4]. The primer and probe sequences are presented in Table 2.

**Table 2.**
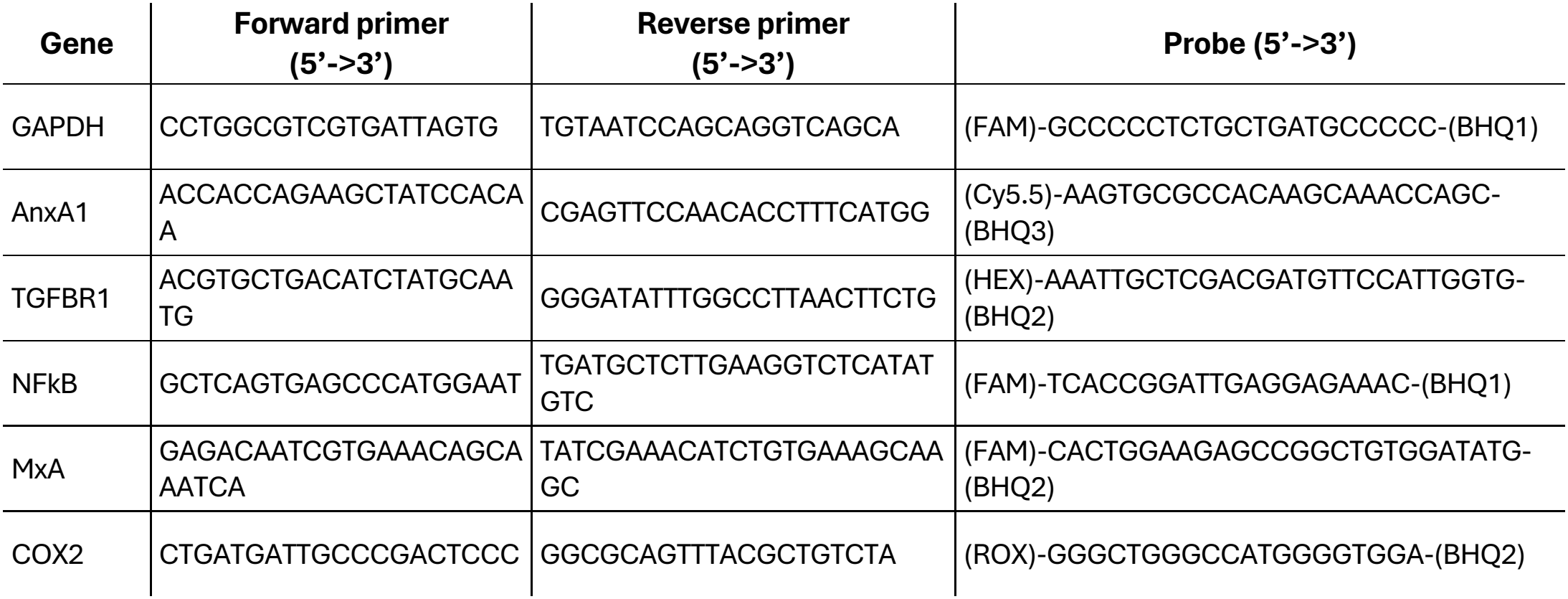
Sequences of primers and TaqMan oligonucleotide probes.

### 2.12 Infection of MDCK cells with influenza A virus in the presence of exosomes

Exosomes (E_FLEH_ and EV_FLEH_) were added to MDCK cells seeded in 96-well plates (15,000 cells per well) at concentrations of 30, 100, 300, and 1,000 particles per well in culture medium (Alpha-MEM; Biolot, Russia) supplemented with 100X Penicillin-Streptomycin (Biolot, Russia). The cells were then incubated for 24 hours at 37 °C in an atmosphere of 5% CO2. Following this, the culture medium was removed, and the MDCK cells were infected with the influenza A/Guangdong-Maonan/SWL/1536/2019 (H1N1)pdm09 virus. Ten-fold serial dilutions of the virus were used, with doses ranging from 3.2 × 10^6^ to 32 TCID_50_/mL (for a 20-hour incubation) or from 3.2 × 10^3^ to 3.2 × 10^−2^ TCID_50_/mL (for a 48-hour incubation), at 37 °C in an atmosphere of 5% CO2. For the 20-hour incubation, infection was carried out in maintenance medium (Alpha-MEM, Biolot, Russia; supplemented with 100X Penicillin-Streptomycin, Biolot, Russia); for the 48-hour incubation, the maintenance medium was supplemented with 1 µg/mL of TPCK-treated trypsin. Results were assessed by in-cell ELISA.

### 2.13 In-cell ELISA

The efficiency of influenza A virus infection in the presence of E and EV was evaluated using an in-cell ELISA, as described in [16]. As primary antibodies, we used the specific mouse monoclonal antibody 6D11 (at a concentration of 1 µg/mL in a solution of 5% non-fat dry milk in PBST), which targets the NP protein of the influenza A virus. As secondary antibodies, we used a goat anti-mouse immunoglobulin conjugated to horseradish peroxidase (GAM-HRP; Bio-Rad, USA), diluted in a solution of 5% non-fat dry milk in PBST. The results were detected via a peroxidase reaction using 100 µL/well of a horseradish peroxidase substrate mixture (IMTEK, Russia). The reaction was stopped by adding 100 µL/well of 1 N sulfuric acid. Absorbance at wavelengths of 450 nm and 655 nm was measured using a CLARIOstar multimode plate reader (BMG Labtech). Statistical analysis of the data was performed using GraphPad Prism 10.0 software, employing a two-way analysis of variance (ANOVA) with adjustments for multiple comparisons.

### 2.14 Analysis of exosomal microRNA targets

The analysis included 16 microRNAs whose levels were altered in the exosomes of A549 cells following infection with the influenza A virus [4]. For each microRNA, lists of potential target genes were retrieved from three databases: TargetScanHuman 8.0, miRDB 6.0, and miRWalk 3.0. Target genes were selected based on the following thresholds: TargetScore ≥ 60 for miRDB; cumulative weighted context++ score ≤ -0.2 for TargetScan; and a score ≥ 0.95, localization within the 3’-UTR, and a seed value of 1 for miRWalk. Gene identifiers were mapped to Entrez Gene IDs using the R packages clusterProfiler (version 4.20.3) and org.Hs.eg.db (version 3.23.1). A gene was considered a consensus target of a given microRNA if the “microRNA–gene” pair appeared in at least two of the three databases after applying the specified filtering criteria.

KEGG pathway enrichment of consensus target gene sets was assessed for each miRNA individually using the `enrichKEGG` function from the `clusterProfiler` R package. Prior to applying the Benjamini-Hochberg correction for multiple comparisons, pathways with the prefix “hsa01” and those categorized under “Human Diseases” were excluded, with the exception of “Influenza A” (hsa05164). The correction was calculated separately for each miRNA. To identify miRNAs associated with enrichment in the TGF-β (hsa04350) and MAPK (hsa04010) pathways, the correction was recalculated collectively across all available miRNA-pathway pairs for these two specific pathways. In a separate analysis, the enrichment of targets for all 16 miRNAs within KEGG pathways classified under “Cancer: overview” and “Cancer: specific types” was evaluated; the Benjamini-Hochberg correction was applied collectively to all miRNA-pathway pairs in this set. Enrichment was considered significant at an FDR < 0.05 (p.adj < 0.05).

Analysis and visualization were performed using R version 4.6.1. The “ggplot2”, “tidyverse”, and “patchwork” packages were used for figure generation. A complete list of consensus target genes for each miRNA is provided in Table S1.

## 3. RESULTS

### 3.1 The effect of exosomes secreted by A549 cells during influenza virus infection on the protein composition of intact cells

To determine the effect of exosomes secreted by A549 cells both in the presence and absence of influenza A virus on the protein composition of intact A549 cells, exosome samples designated as E_A549_ and EV_A549_ were prepared. EA549 refers to exosomes isolated from the supernatants of A549 cells not infected with the influenza virus, while **EV**_**A549**_ refers to exosomes isolated from the supernatants of A549 cells infected with the influenza A virus. The isolation, characterization, and purification of the exosomes (to remove viral particles) were performed according to the methodology described in [4]. Using dot blotting with antibodies against the exosome marker protein HLA-I and the influenza virus structural protein NP, fractions containing exosomes (HLA-I positive) that were free of nucleoprotein were selected and pooled (Figure 2A). Additionally, the morphological characteristics of the obtained samples were analyzed via transmission electron microscopy (Figure 2B). The samples contained cup-shaped vesicles measuring up to 100 nm, which is consistent with the characteristics of exosomes. Thus, E_A549_ and EV_A549_ samples were successfully isolated.

**Figure 2.**
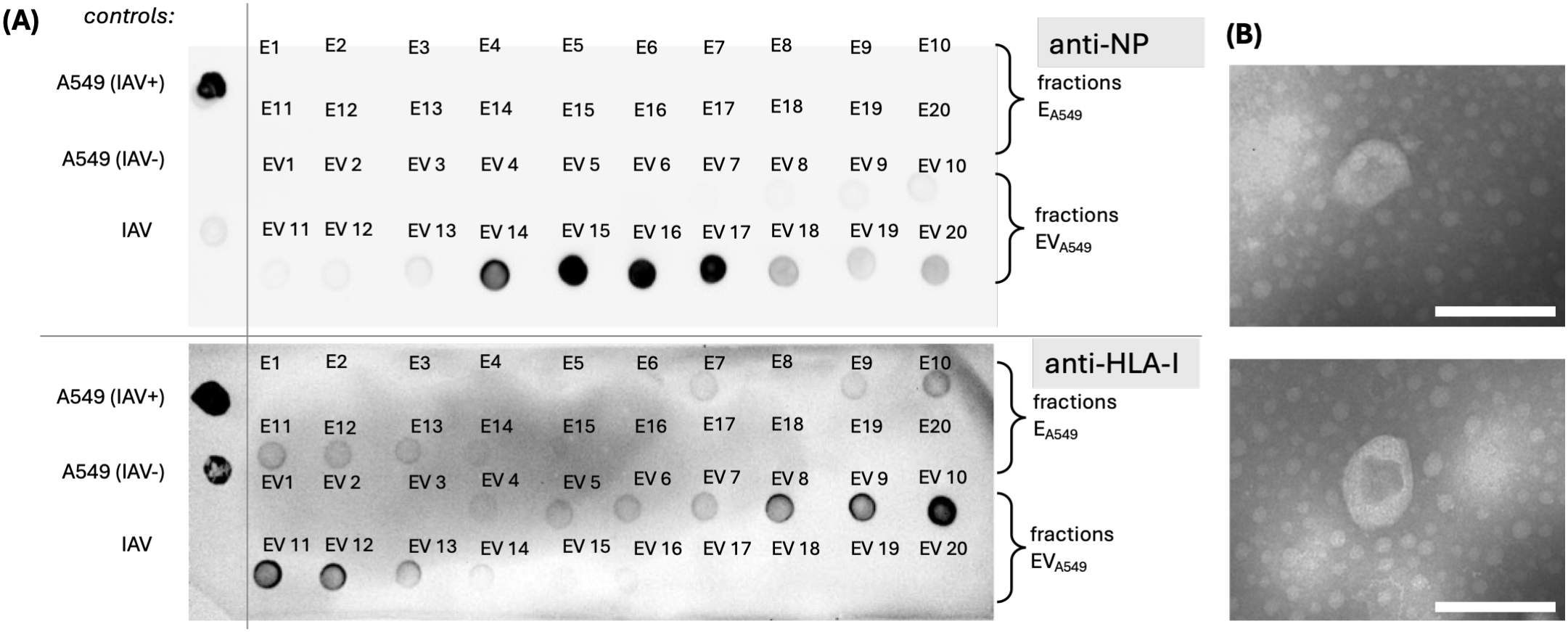
**(A)** Dot blotting results using antibodies against the IAV structural protein NP (anti-NP) and the exosome marker protein HLA-I (anti-HLA-I). The top two rows represent exosome samples isolated from uninfected cells (E1–E10 and E11–E20, respectively), while the bottom two rows represent exosomes isolated from infected cells (EV1–EV10 and EV11–EV20, respectively). A549 (IAV+) denotes A549 cells infected with influenza A virus; A549 (IAV–) denotes intact A549 cells; IAV refers to a control sample of viral particles. Fractions EV9–EV12 (positive for HLA-I and negative for NP) were pooled (designated EV_A549_), as were the corresponding fractions E9–E12, which share the same buoyant density (designated E_A549_). **(B)** Electron micrographs of the E_A549_ (top) and EV_A549_ (bottom) samples. The scale bar represents 100 nm

The isolated exosome samples were applied to intact A549 cells at a ratio of 100 exosomes per cell; 24 hours later, the protein composition of these cells was evaluated. All obtained samples (A549 - intact A549 cells, A549-E_A549_ - A549 cells treated with E_A549_ exosomes, A549-EV_A549_ - A549 cells treated with EV_A549_ exosomes) were labeled with Cy3 or Cy5 dyes, mixed in pairs and separated using PAGE. In each lane, 33 bands were identified and subjected to densitometric analysis, followed by statistical processing of the data. In parallel, unlabeled samples were also separated by SDS-PAGE, and the 33 bands were then analyzed via mass spectrometry. The proteins that were reliably identified are presented in Table 3.

**Table 3.** Results of protein identification by mass spectrometry. The table lists protein names from the SwissProt database (“Protein”) and their corresponding database identifiers (“Database ID”), the identification scores along with the threshold values indicating the reliability of the identification (“Score/Threshold”), and the theoretical molecular mass (MM, kDa). An identification is considered reliable if the score exceeds the threshold value.

| **Band Nº** | **Protein** | **Database ID** | **Score / Threshold** | **MM, kDa** |
|---|---|---|---|---|
| **11** | Heat shock protein HSP 90 | HS90A_HUMAN | 126/56 | 84.6 |
| **15** | Pyruvate kinase PKM | KPYM_HUMAN | 97/56 | 57.9 |
| **18** | Alpha-enolase | ENOA_HUMAN | 60/56 | 47.1 |
|  | Actin, cytoplasmic 1 | ACTB_HUMAN | 86/56 | 41.7 |
| **19** | Glyceraldehyde-3-phosphate dehydrogenase | G3P_HUMAN | 86/56 | 36.0 |
|  | Annexin A2 | ANXA2_HUMAN | 74/56 | 38.5 |
|  | Aldose reductase | ALDR_HUMAN | 63/56 | 35.8 |
| **22** | Tropomyosin alpha-3 chain | TPM3_HUMAN | 66/56 | 32.9 |
|  | TGF-beta receptor type-1 | TGFR1_HUMAN | 66/56 | 55.9 |
| **25** | Triosephosphate isomerase | TPIS_HUMAN | 61/56 | 30.7 |

For the reliably identified proteins, the significance of differences in their relative concentrations between the A549, A549-E_A549_, and A549-EV_A549_ samples was evaluated. The results are presented in Figure 3.

**Figure 3.**
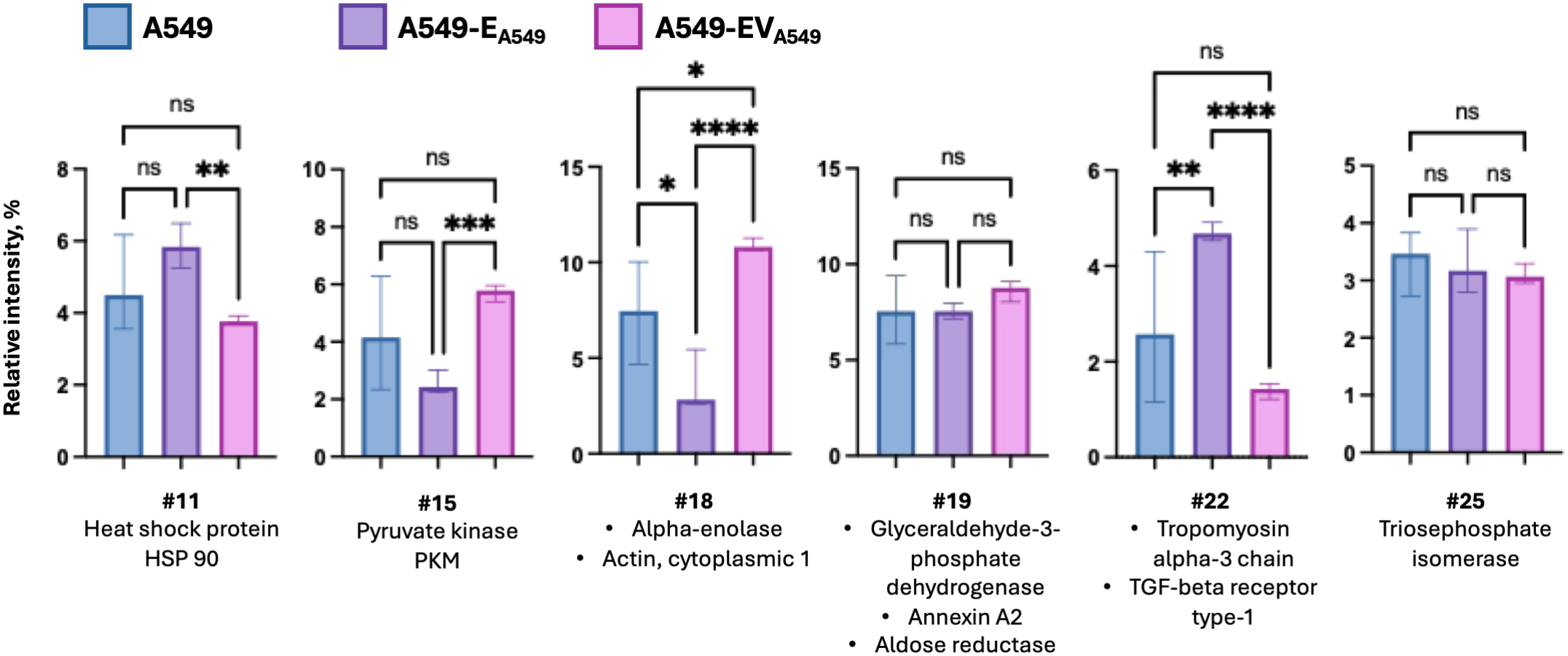
Relative intensity of the fluorescent signal from protein bands detected in cell lysates (A549, A549-E_A549_, and A549-EV_A549_). Values are expressed as a percentage of the total intensity of the bands in each lane and are plotted as medians with interquartile ranges. Statistical analysis was performed using one-way ANOVA (* – p < 0.05, ** – p < 0.01, *** – p < 0.001, **** – p < 0.0001, ns – no statistically significant differences).

It was determined that the concentrations of proteins such as glyceraldehyde-3-phosphate dehydrogenase, aldo-keto reductase, annexin, and triosephosphate isomerase remain unchanged when A549 cells are exposed to exosomes isolated from infected cells; in contrast, the concentrations of tropomyosin alpha-3 chain, the TGF-β receptor, alpha-enolase, actin, pyruvate kinase, and the heat shock protein HSP90 are altered. An analysis of protein functions reveals that those with increased concentrations are involved in the final stages of glycolysis [17,18], whereas the concentration of glyceraldehyde-3-phosphate dehydrogenase—which catalyzes the first stage of glycolysis [19], remains unchanged. Meanwhile, proteins that show a decrease in concentration are involved in protein folding [20], and in the cellular immune response, facilitating the transmission of signals from cell-surface cytokines into the cytoplasm [21].

Thus, in the context of analyzing the cellular immune response during a viral infection and investigating the role of exosomes in the pathogenesis of influenza, the TGF-β receptor can be considered a potential target for the action of these exosomes.

### 3.2 The effect of exosomes secreted by FLEH cells on influenza virus replication

To date, our analyses have focused on exosomes isolated from A549 cells, which represent a human lung adenocarcinoma cell line [4]. However, to exclude the potential contribution of tumor-derived microRNAs or other factors, which might be transported via exosomes but are absent in normal cells, we also isolated exosomes from FLEH cells, both infected and uninfected with the influenza virus (designated as EV_FLEH_ and E_FLEH_ respectively). These exosomes were isolated, purified to remove any influenza virus, and characterized using the same methodology previously described for the A549 cell line.

Given that previous findings indicated that E_A549_ exosomes inhibit influenza virus infection, while EV_A549_ exosomes promote the infection of MDCK cells by influenza A virus, this study investigated the impact of E_FLEH_ and EV_FLEH_ exosomes on the efficiency of influenza infection in MDCK cells. The exosomes were applied to the cells at a ratio of 10, 100, or 1000 exosomes per cell. Twenty-four hours after this treatment, the cells were infected with influenza A virus (IAV) at various doses. Subsequently, the efficiency of viral replication was assessed via in-cell ELISA by quantifying the levels of the viral nucleoprotein (NP) present within the cells (Figure 4).

**Figure 4.**
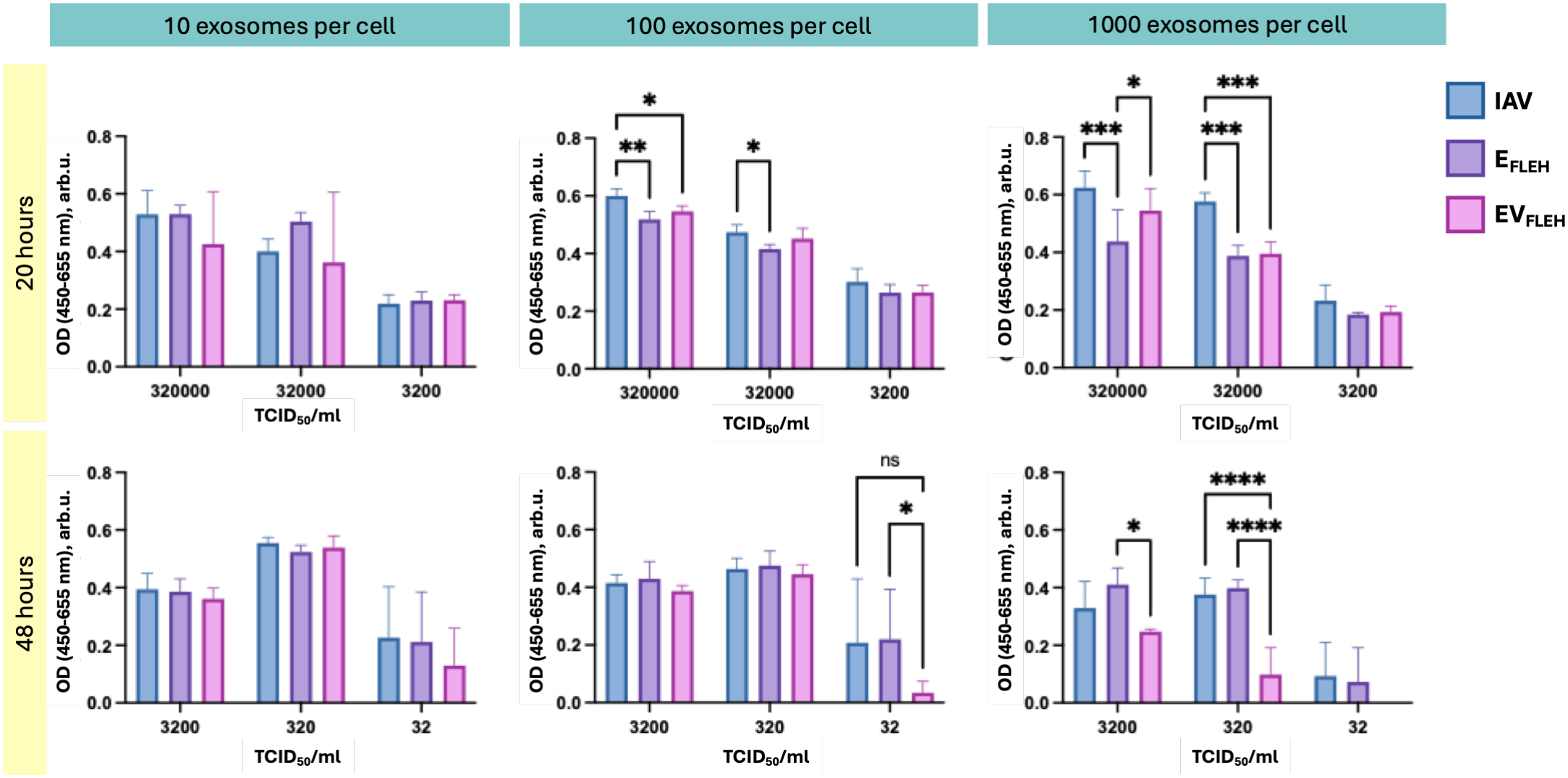
Relative levels of nucleoprotein in MDCK cells infected with influenza A virus, in the presence of E_FLEH_ and EV_FLEH_ exosomes (at 10, 100, or 1000 exosomes per cell), measured 20 and 48 hours post-infection using in-cell ELISA. IAV – influenza A virus, refers to MDCK cells infected with influenza A virus that were not treated with exosomes; OD – optical density; arb.u. – arbitrary units. Statistical analysis was performed using a two-way ANOVA with correction for multiple comparisons (* – p < 0.05, ** – p < 0.01, ****– p < 0.0001)

Based on the results of the in-cell ELISA, it can be concluded that 20 hours post-infection, the level of nucleoprotein in MDCK cells treated with E_FLEH_ or EV_FLEH_, at doses of 100 and 1000 exosomes per cell is significantly lower compared to cells not treated with exosomes. At 48 hours post-infection, a significant reduction in nucleoprotein levels is observed in the presence of EV_FLEH_ (at doses of 100 and 1000 exosomes per cell) compared to both untreated cells and cells treated with E_FLEH_. Thus, both E_FLEH_ and EV_FLEH_ reduce the replication efficiency of the influenza A virus at a dose-dependent manner.

### 3.3 The effect of exosomes secreted by FLEH cells on the expression of the genes *AnxA1, COX2, NFkB, MxA*, and *TGFBR1*

In the next stage of the study, the effects of E_FLEH_ and EV_FLEH_ on the expression of the genes *AnxA1, COX2, NFkB, MxA* and *TGFBR1* were evaluated (Figure 5). The genes *AnxA1, COX2, NFkB*, and *MxA* had been investigated previously when assessing the effects of exosomes E_A549_ and EV_A549_. The *TGFBR1* gene was selected based on the results from section 3.1, as the concentration of this protein was found to change upon exposure to EV_A549_.

**Figure 5.**
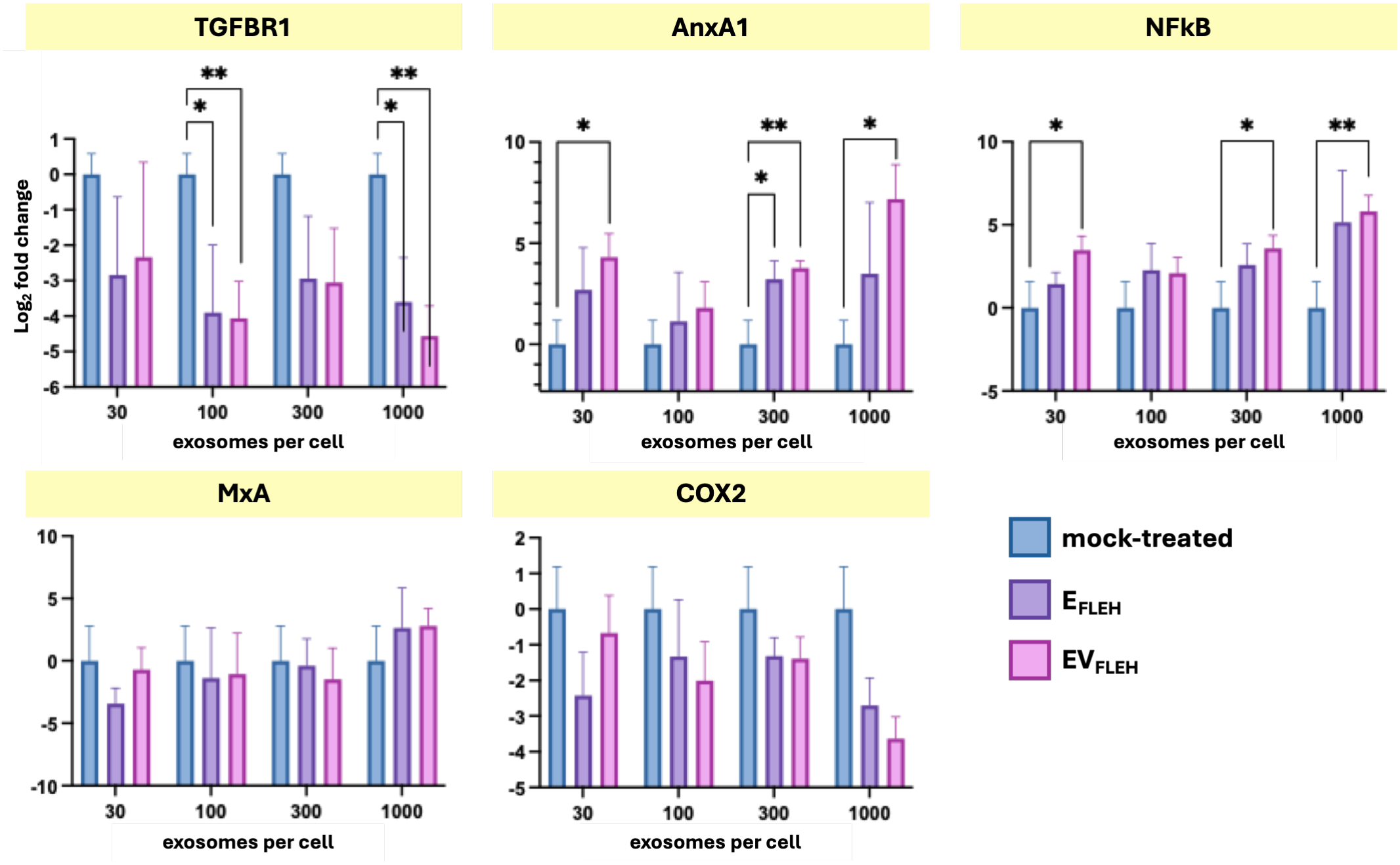
Changes in the gene expression profile of *ANXA1, NFkB, TGFBR1, COX2*, and *MxA* in A549 cells following exposure to E_FLEH_ or EV_FLEH_ at doses of 30, 100, 300, and 1000 exosomes per cell. E_FLEH_ – exosomes from intact cells; EV_FLEH_ – exosomes from infected cells; Mock-treated – untreated cell control. For each gene, the eight treatment conditions were compared against the mock-treated control using a Brown-Forsythe and Welch one-way ANOVA, followed by Dunnett’s T3 multiple comparisons test. To compare the E and EV groups at each exosome dose, a two-way ANOVA was performed, followed by a Šídák correction. * - p < 0.05, ** - p < 0.01

Based on the PCR results, it can be concluded that EV_FLEH_ lead to an increase in the expression of the *AnxA1* and *NFkB* genes. A similar trend is observed for E_FLEH_, though significant differences are seen only for *AnxA1* at a dose of 300 exosomes per cell. Both E_FLEH_ and EV_FLEH_ result in a decrease in *TGFBR1* expression. These findings are consistent with the data obtained earlier (section 3.2) regarding the reduced efficiency of influenza virus replication in the presence of EV_FLEH_. It should be noted that the expression of the *COX2* and *MxA* genes did not change significantly, which indicates the absence of the virus in the samples.

## 4. DISCUSSION

Previously, in our work,[4] we demonstrated that exosomes secreted by infected A549 cells can suppress several genes associated with the immune response, while the replication of influenza A virus (IAV) was enhanced in intact cells treated with these exosomes (designated as EV_A549_). In the present study, we further investigated this effect by examining changes in the protein composition of A549 cells following exposure to exosomes from uninfected (E_A549_) or infected (EV_A549_) cells. Since the exosome isolation process, using a sucrose gradient, involved selecting fractions that were positive for an exosomal marker protein, but negative for influenza virus structural proteins (Figure 2), the resulting samples allow for an assessment of the effects specifically mediated by exosome-transported biomolecules, while excluding any contribution from viral particle contamination.

Through densitometric analysis of fluorescently labeled protein bands – resolved via SDS-PAGE and subsequently identified by mass spectrometry – we observed that the concentrations of several proteins were altered upon exposure to EVA549 exosomes (Figure 3). Of particular interest is the observed decrease in the concentration of the TGF-β1 receptor; TGF-β signaling plays a critical role in modulating both innate and adaptive immune responses, where excessive TGF-β activity can lead to immunosuppression, while a deficiency may result in inflammation and fibrosis [22]. Notably, subsequent experiments revealed that exosomes derived from infected cells also reduced the expression of the *TGFBR1* gene in A549 cells, while simultaneously suppressing influenza A virus replication in MDCK cells. This suggests that TGFBR1 may be a potential target through which exosomes influence a cell’s susceptibility to a virus.

Exosomes carry a variety of biological molecules, including membrane and cytosolic proteins, nucleic acids (mRNA, DNA, and microRNA), lipids, and amino acids. The transfer of molecules from one cell to another via exosomes can affect gene expression and the protein composition of the recipient cell [23]. Receptors located on the surface of exosomes can interact with receptors on the cell surface, thereby triggering intracellular signaling cascades. Changes in gene expression induced by exosomes are primarily attributed to the transfer of microRNAs—both cellular and viral [24]. The literature describes various mechanisms by which exosomes modulate TGFBR1; for instance, the receptor itself can be incorporated into exosomes and transported between cells [25,26], or exosomes may carry microRNAs that act on TGFBR1—either directly or indirectly—by targeting other components of the same signaling pathway [27].

Based on the microRNA abundance profile in E_A549_ and EV_A549_ exosomes, which we previously published [4], we evaluated the potential for the regulation of various signaling pathways, including the TGF-β pathway (Fig. 6).

**Figure 6.**
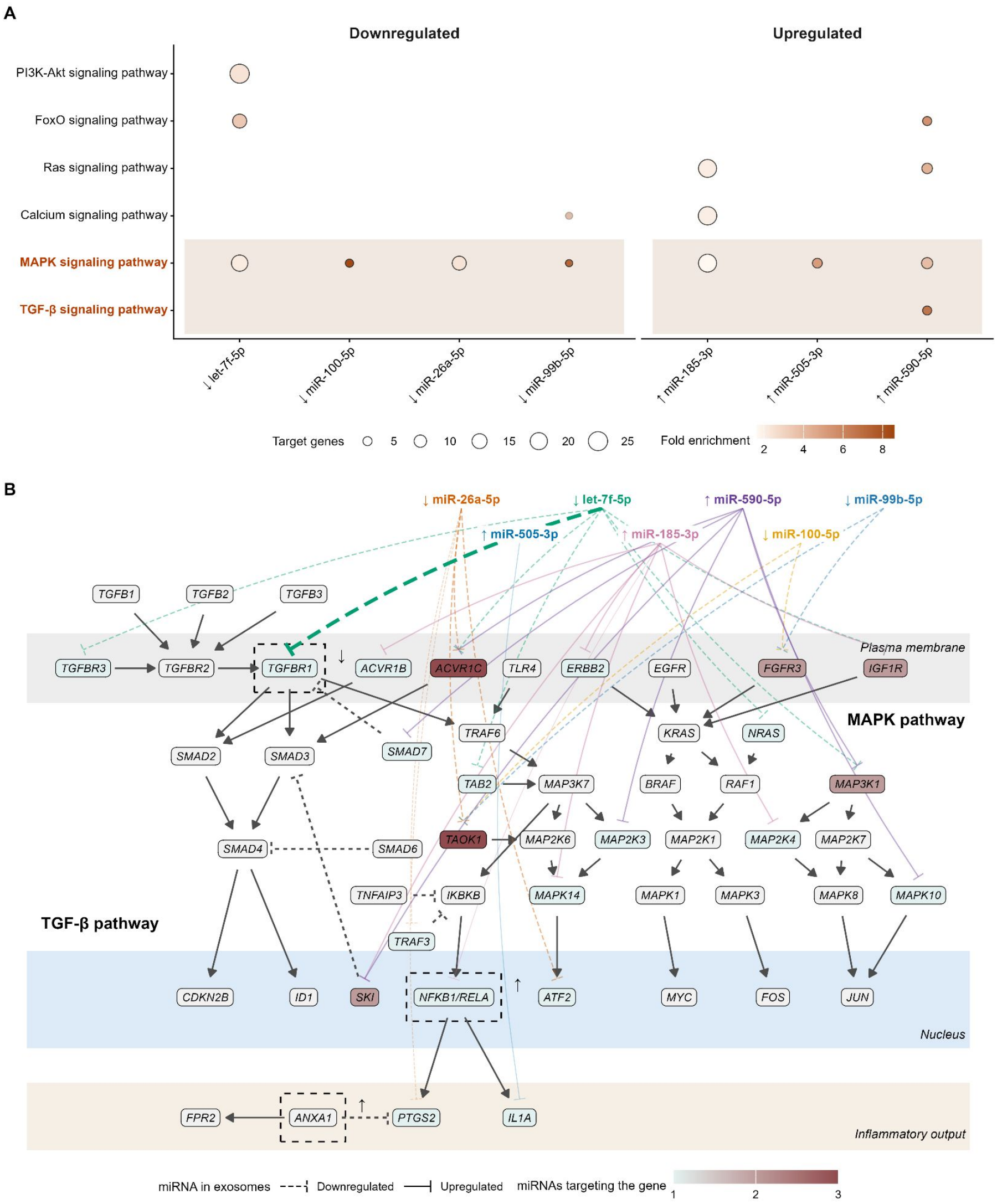
Predicted targets of exosomal microRNAs in the MAPK and TGF-β signaling pathways. (A) Enrichment of KEGG pathways among consensus targets (found in ≥ 2 out of 3 databases) of microRNAs that were differentially expressed in A549 cell-derived exosomes following influenza A virus infection. The size of each dot represents the number of target genes within a pathway, while the color indicates the fold enrichment. Solid dots: FDR < 0.05 (for the MAPK and TGF-β signaling pathways, the FDR was adjusted for the “microRNA × 2 pathways” family; for other pathways, the adjustment was performed within the set of microRNA targets); semi-transparent dots: p < 0.05. Pathways selected prior to the analysis are highlighted in red. The left panel shows microRNAs that are downregulated in EV compared to E, while the right panel shows those that are upregulated. (B) Simplified schematic of KEGG pathways hsa04350 and hsa04010. Solid gray arrows indicate activation, and dashed lines indicate inhibition. Colored lines connect microRNAs to their respective targets. The color of the gene box indicates the number of microRNAs targeting that gene. Genes selected for further analysis are outlined with dashed boxes.

**Figure 7.**
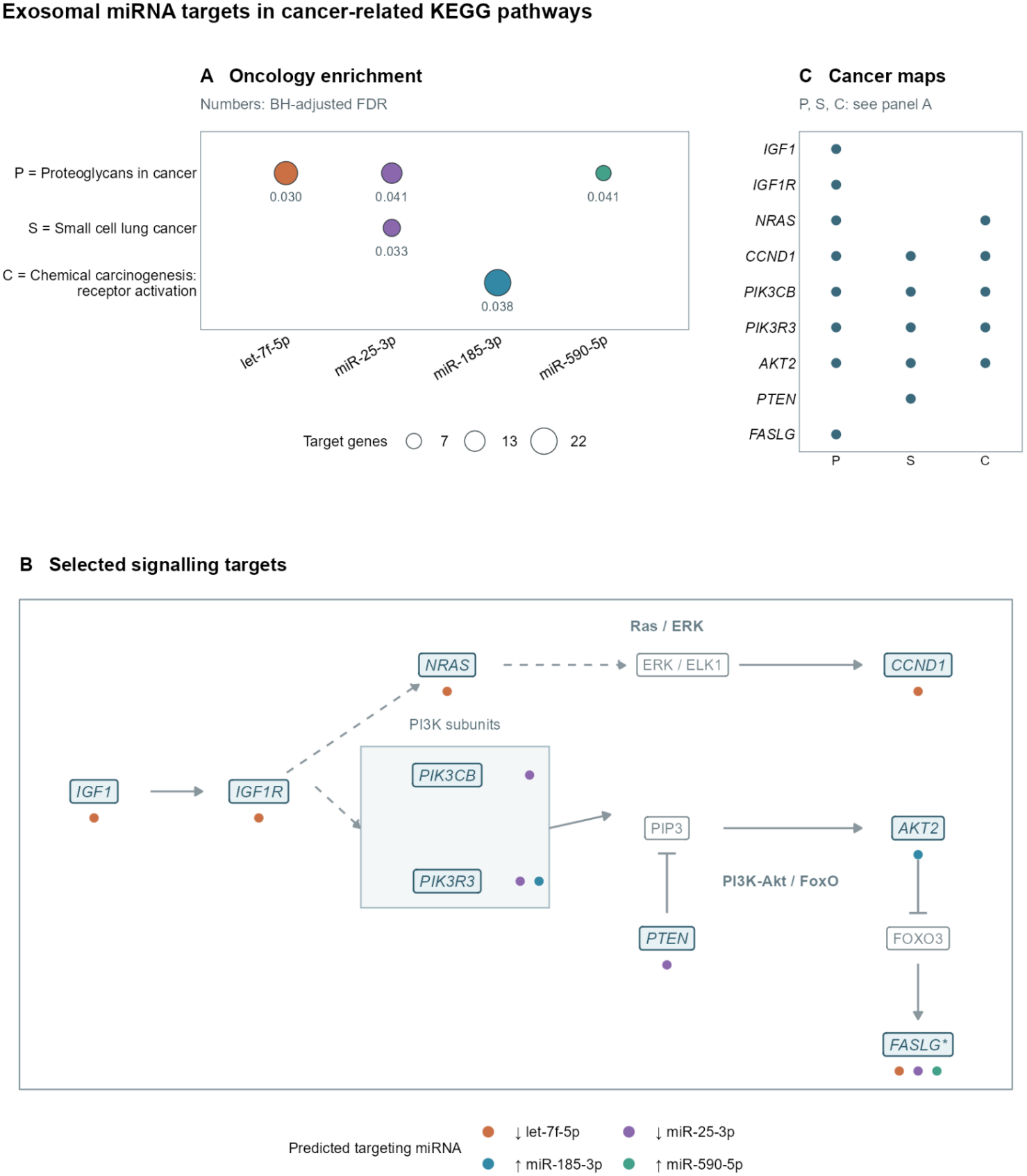
Predicted target genes of exosomal miRNAs in KEGG cancer pathways. (A) Results of enrichment analysis for the target genes of 4/16 miRNAs within KEGG pathways: P – Proteoglycans in cancer, S – Small cell lung cancer, C – Chemical carcinogenesis: receptor activation. The size of the circles corresponds to the number of target genes; the numerical labels represent FDR values adjusted using the Benjamini-Hochberg procedure. (B) Mapping of selected target genes within the Ras/ERK and PI3K-Akt/FoxO signaling cascades. Shaded boxes represent target genes predicted by multiple databases, while transparent boxes represent additional components of the signaling pathways (included to provide better context for the signaling cascades). Colored dots indicate miRNAs that may target a given gene. The symbols ↓ and ↑ denote a decrease or increase in miRNA levels in the EV group relative to the E group. Arrows indicate activation or regulation of expression. An asterisk (*) marks FASLG, for which at least one of the depicted miRNA interactions is predicted by all three databases. (C) Representation of the target genes on the KEGG pathway maps for P, S, and C

As shown in Figure 6, the pool of microRNAs whose levels change upon infection of A549 cells with the influenza virus is involved in the regulation of genes within the MAPK and TGF-β signaling pathways; this may account for the observed change in TGFBR1 concentration following stimulation with EV_A549_. However, further research is required to validate the link between specific microRNAs and TGFBR1 levels.

Previously, in our work [4], we demonstrated that microRNAs, whose levels change in EV_A549_ (exosomes derived from infected A549 cells) compared to E_A549_ (exosomes from uninfected A549 cells), play a dual role in the cellular immune response. Furthermore, exosomes isolated from A549 cells infected with the virus were found to promote viral replication. In the present study, using a model of normal cells (human fetal lung fibroblasts, or FLEH), we observed the opposite effect: viral replication was reduced, primarily due to the action of exosomes derived from these normal cells (EV_FLEH_) (Figure 4). The observed differences in how exosomes from tumor cells (A549) versus normal cells (FLEH) affect influenza virus replication may be attributed to variations in the molecular cargo carried by these exosomes. It has been shown that A549 cells are enriched in oncogenic and immunosuppressive proteins and microRNAs [28,29]. Consequently, upon influenza virus infection, the Since the composition of E_FLEH_ and E_A549_ differs under uninfected conditions, it can be hypothesized that, upon influenza virus infection, exosomes secreted by FLEH cells may become enriched in molecules that stimulate innate immunity, a process that leads to a reduction in influenza virus replication when exposed to EV_FLEH_. The difference in the effect that exosomes secreted by A549 and FLEH cells during viral infection have on intact cells is further confirmed by changes in the expression of the *AnxA1* and *NFkB* genes (Figure 5). In the present study, stimulation of A549 cells with EV_FLEH_ (extracellular vesicles from FLEH cells) led to an increase in the expression of these genes, contrary to the findings in, where they were suppressed[4], while the expression of *MxA* and *COX2* remained stable, indicating the absence of a virus in the samples. This hypothesis requires further validation, specifically through an investigation into how the composition of exosomes secreted by FLEH cells changes upon viral infection.

## 5. CONCLUSION

This study demonstrates that exosomes secreted by A549 cells infected with the influenza A virus can alter the protein profile of uninfected (intact) cells. One of the proteins whose concentration decreased following exposure to these exosomes was the TGF-β1 receptor, which plays a role in the cellular immune response. The effect of exosomes secreted by infected cells was also examined in a model using FLEH cells, where it was shown that these exosomes can suppress the expression of the *TGFBR1* gene. These findings warrant further investigation, specifically the identification of the specific molecules (such as microRNAs) carried by exosomes from infected cells that may influence *TGFBR1* gene expression and the corresponding protein levels. Nevertheless, the observed reduction in TGFBR1 expression at both the protein and transcript levels suggests that the TGF-β receptor may be a potential target for exosome-mediated effects in the pathogenesis of influenza.

The previously observed effect of exosomes secreted by infected A549 tumor cells on influenza virus replication was tested on normal cells: human fetal lung fibroblasts. It was found that these exosomes EV_FLEH_ (derived from human fetal lung fibroblasts) reduce the efficiency of influenza virus replication in a dose-dependent manner, an effect opposite to that previously observed with exosomes EV_A549_. Thus, the direction of an exosome’s effect may depend on the producer cell type. An important area of research involves assessing how viral infection affects tumor cells and the composition of the exosomes they produce, a topic relevant, for instance, to the development of oncolytic viruses. However, when investigating the role of exosomes in the pathogenesis of influenza, it is essential to rely on results obtained using normal cells or laboratory animals.

## Supporting information

consensus targets

## CRediT author statement

Gavrilova N.V. — investigation, formal analysis, visualization, writing—original draft, writing—review and editing, funding acquisition; Kirenskaya V.V. — investigation, formal analysis, visualization, writing—original draft; Klochev A.S. — investigation, formal analysis, visualization, writing—original draft; Dovbysh O.V. — investigation, formal analysis, visualization, writing—original draft; Verlov N.A. — formal analysis; Burdakov V. S. — formal analysis; Sokolov A. V. — methodology; Sakhenberg E.I. – methodology; Vasin A.V. — conceptualization and resources; Zabrodskaya Y.A. – investigation, formal analysis, writing—original draft, writing—review and editing, visualization, project administration. All authors have read and agreed to the published version of the manuscript.

## Acknowledgments

The authors express their gratitude to Vladimir Valeryevich Egorov, a leading researcher at the Laboratory of Systems Virology at the A.A. Smorodintsev Research Institute of Influenza (Ministry of Health of the Russian Federation), for a fruitful discussion of the results.

